# Unsupplemented human plasma supports long-term colony maintenance and *Plasmodium falciparum* infection in *Anopheles stephensi*

**DOI:** 10.64898/2026.12.20.775655

**Authors:** Sean A. Lynch, Juanita M. Heunis, Satomi Okano, Fiona H. Amante, Bridget E. Barber

## Abstract

Laboratory colonies of *Anopheles stephensi* require regular blood feeding, presenting logistical, ethical and biosafety challenges associated with blood procurement. We evaluated unsupplemented human plasma as an alternative to fresh human whole blood for colony maintenance. Feeding success, reproductive performance, immature development, adult body size and susceptibility to *Plasmodium falciparum* infection were compared between blood- and plasma-reared colonies. Feeding success exceeded 95% in both colonies. Among females that laid eggs, plasma-reared mosquitoes laid approximately one-third fewer eggs, while no clear differences in oviposition frequency or hatching success were detected. Pupation success and adult body size differed little between colonies. The plasma-reared colony was maintained for 42 successive generations using plasma stored frozen for up to 27 months. Following infectious membrane feeding, mean oocyst counts were approximately 34% lower in plasma-reared mosquitoes, although no clear difference in infection prevalence was detected. Plasma-reared mosquitoes supported parasite development to the salivary-gland sporozoite stage. These findings demonstrate that human plasma can support long-term *An. stephensi* colony maintenance without supplemental feeding stimulants, simplifying meal preparation and reducing reliance on frequent blood collections.

## INTRODUCTION

Laboratory colonies of *Anopheles* mosquitoes are essential for research into malaria transmission, insecticide resistance and the development of novel vector control interventions [1, 2, 3]. Among these species, *Anopheles stephensi* has received increasing attention following its rapid spread in Africa, where its adaptation to urban environments and resistance to commonly used insecticides present additional challenges to malaria control [2, 4, 5]. Reliable, cost-effective and scalable methods for maintaining laboratory colonies are therefore of increasing importance.

As an anautogenous species, female *An. stephensi* depend on nutrients normally obtained from vertebrate blood for egg development. Laboratory colonies are typically maintained through direct feeding on animals or membrane feeding using human or animal blood [6, 7]. These approaches present logistical, ethical and biosafety challenges, including the need for animal facilities or regular access to screened blood [6, 8]. Variation among blood donors and host species can influence mosquito feeding success, egg production and offspring development [9, 10], while the limited shelf life of whole blood necessitates frequent procurement and limits opportunities for diet standardisation [6].

An effective blood meal alternative should support feeding, egg production and offspring fitness comparable to that achieved with whole blood [6]. Several alternative diets have been developed for *Anopheles* mosquitoes, including BLOODless [11, 12] and SkitoSnack [7, 13]. These formulations combine nutrients with feeding stimulants such as adenosine triphosphate (ATP) and supplemental sources of iron, including bovine haemoglobin or iron salts. Although effective, these diets remain relatively complex to prepare and require specialised reagents.

Human plasma offers a potentially simpler alternative. Although largely devoid of red blood cell-associated haem iron, plasma retains circulating proteins, lipids and other metabolites, as well as transferrin-bound iron, which mosquitoes have been shown to utilise [14, 15]. Plasma can also be pooled from multiple donors without the red blood cell incompatibility concerns associated with pooling whole blood [16]. Large batches of pooled plasma can be stored frozen, reducing variation in diet composition between feeds and the need for frequent blood procurement.

Baughman et al. (2017) demonstrated that ATP-supplemented human plasma could support feeding, reproduction and colony maintenance in both *Anopheles* and *Aedes* mosquitoes, and that the formulation remained effective following refrigeration, freezing and lyophilisation [17]. However, whether plasma alone can support feeding and long-term colony maintenance remains unclear. Eliminating the need for ATP supplementation would further simplify diet preparation and allow the direct use of stored plasma for mosquito feeding.

Beyond colony maintenance, it is important to establish whether mosquitoes reared on alternative diets remain suitable for malaria transmission studies. Mosquito nutrition can influence both susceptibility to infection and subsequent parasite development, potentially affecting their utility as experimental models [18, 19].

In this study, we evaluated unsupplemented human plasma as an alternative to fresh human whole blood for *An. stephensi* colony maintenance. We compared feeding success, reproductive performance, immature development and adult body size between plasma- and blood-reared colonies. We also assessed the suitability of plasma for mosquito rearing following extended frozen storage and determined whether plasma-reared mosquitoes remained susceptible to experimental *Plasmodium falciparum* infection and supported subsequent parasite development.

## RESULTS

### Feeding success and reproductive performance

Feeding success and reproductive performance were compared between the plasma- and blood-reared colonies across three independent experiments using mosquitoes from successive generations (F30, F31, and F32). Females were offered their respective colony diets via membrane feeder. Feeding success was 100% (98/98) in the blood-reared colony and 96.1% (98/102) in the plasma-reared colony (p = 0.123; Fig. 1a). Among females that fed, survival to day 3 was 94.9% (93/98) and 99.0% (97/98), respectively (p = 0.210; Fig. 1b).

**Figure 1.**
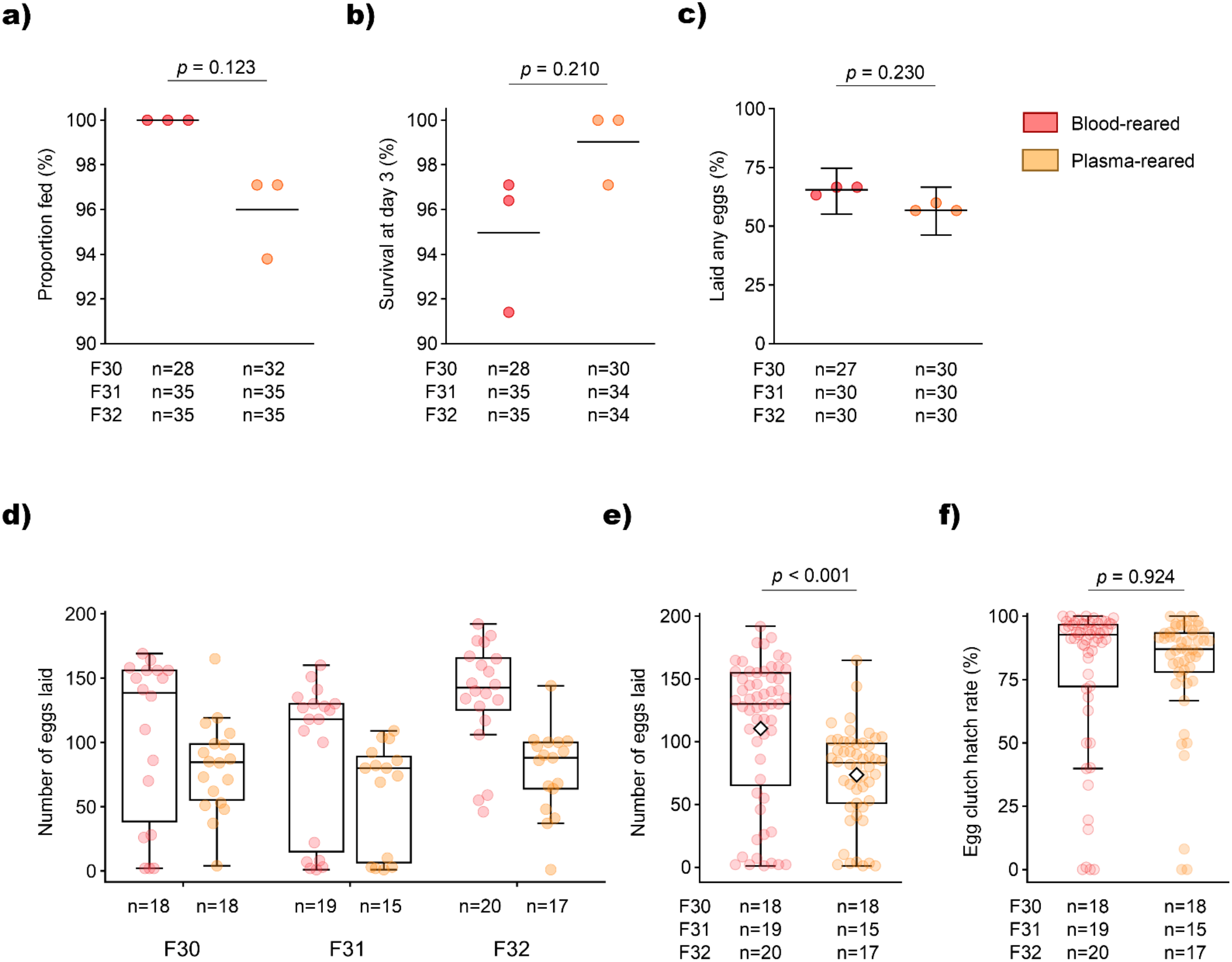
Feeding success and reproductive performance of blood- and plasma-reared *Anopheles stephensi.* Three independent experiments were performed with mosquitoes from generations F30, F31, and F32. (a) Feeding success among females offered a meal. (b) Survival to day 3 among fed females. (c) Proportion of individually tubed females that laid at least one egg. (d) Egg counts among laying females by experiment and (e) across all experiments pooled. (f) Hatch proportions of individual egg clutches. Circles in (a−c) represent observed proportions in individual experiments. Circles in (d−f) represent individual mosquito observations. Boxplots show the median and interquartile range (IQR), with whiskers at 1.5 IQR. Diamonds in (e) indicate pooled means. P values are unadjusted and were obtained using exact Cochran-Mantel-Haenszel tests stratified by experiment (a,b), likelihood-ratio tests in the (c) binomial and (e) zero-truncated Conway-Maxwell-Poisson count components of a hurdle model, and a beta-binomial likelihood-ratio test (f). Sample sizes (n) indicate the number of females assessed for each outcome in each experiment.

Of the 177 females assessed for oviposition, 65.5% (57/87) of blood-reared females and 57.8% (52/90) of plasma-reared females laid at least one egg (Fig. 1c). Two plasma-reared females became stuck to their eggs and were included in the analysis of oviposition success but excluded from egg quantification analysis. After adjusting for experiment, the probability of laying eggs did not differ significantly between blood- and plasma-reared females (65.6% vs 56.8%; difference 8.9% [95% CI −5.6 – 23.3%]; likelihood-ratio χ²(1) = 1.441, p = 0.230).

Among females with quantifiable egg clutches, mean egg counts were 110.6 (n = 57) in the blood-reared colony and 73.5 (n = 50) in the plasma-reared colony (Fig. 1d,e). After adjusting for experiment, the estimated mean difference between plasma- and blood-reared females was −37.1 eggs per clutch (95% CI −57.8 to −16.4; p < 0.001) equivalent to a ratio of 0.66 (95% CI 0.53–0.84; Fig. 1e). The sensitivity analysis using a linear model gave a similar estimate (mean difference, −37.5 eggs; 95% CI −56.1 to −18.9; p < 0.001).

The mean proportion of eggs that hatched per female was 78.4% in the blood-reared colony and 80.1% in the plasma-reared colony. After adjusting for experiment, the probability of hatching did not differ significantly between blood- and plasma-reared females (76.2% vs 75.8%; plasma-to-blood odds ratio, 0.98 [95% CI 0.64–1.51]; p = 0.924; Fig. 1f). The sensitivity analysis yielded a consistent result (Wilcoxon rank-sum test; Hodges-Lehmann shift, plasma minus blood, +0.03, 95% CI −0.01 to 0.07; p = 0.18).

### Long-term colony maintenance and immature development

The plasma-reared colony was successfully maintained for 42 consecutive generations using two pools of unsupplemented human plasma. The first pool had been stored at −20°C for 11 months before initial use and supported colony maintenance for a further 16 months, demonstrating its suitability for mosquito rearing after 27 months of frozen storage. The second pool was prepared two weeks prior to use and supported colony maintenance after nine months of frozen storage.

Pupation success and immature-stage mortality were assessed through day 12 post-oviposition across all 42 generations, with individuals recorded on day 13 classified as remaining larvae on day 12 for analysis. During generations F1−F24 (plasma pool 1), mean pupation success was 90.5% and 89.3% in the blood- and plasma-reared colonies, respectively, with a mean paired difference of −1.1% (SD, 3.9%; Fig 2a,b). During generations F25−F42 (plasma pool 2), the respective yields were 94.2% and 92.8%, a mean difference of −1.5% (SD, 2.7%).

**Figure 2.**
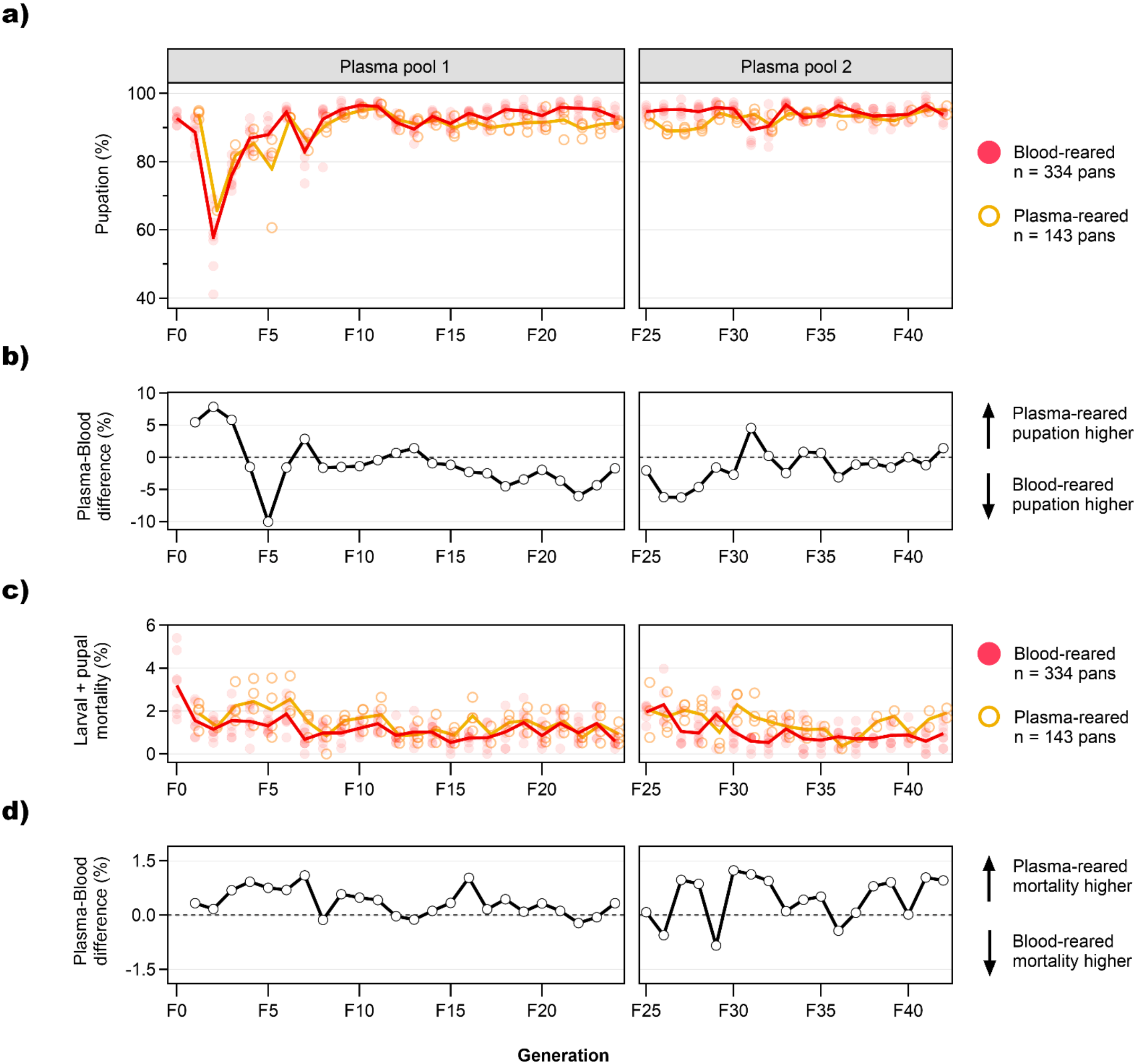
Pupation success and immature-stage mortality in blood- and plasma-reared colonies across 42 generations. Larvae from both colonies were reared in pans containing approximately 400 larvae each. Outcomes were assessed through day 12 post-egg laying, with observations recorded on day 13 retrospectively classified as remaining larvae on day 12 to standardise the observation period. (a) Pupation success, defined as the number of viable pupae as a proportion of all recorded individuals in each pan. (b) Difference in mean pupation success between colonies at each generation. (c) Immature-stage mortality, defined as the combined number of dead larvae and dead pupae as a proportion of all recorded individuals in each pan. (d) Difference in mean immature-stage mortality between colonies at each generation. Individual points in (a,c) represent observations from individual larval pans, and lines connect the mean values for each colony within each generation. Points in (b,d) represent generation-specific plasma-minus-blood differences. Dashed horizontal lines indicate no difference between colonies. Plasma pool 1 was used during generations F1–F24 and plasma pool 2 during generations F25–F42. Observations at F0 represent the blood-reared parental generation before establishment of the plasma-reared colony and are shown for reference only. Sample sizes (n) indicate the total number of larval pans included for each colony. Comparisons are descriptive, and no hypothesis tests were performed.

Mean immature-stage mortality was 1.1% in the blood-reared and 1.5% in the plasma-reared colony during generations F1−F24, and 1.0% and 1.5%, respectively, during generations F25−F42 (Fig. 2c,d). Across the 42 paired generations, the plasma-reared colony had lower mean pupation success in 30 generations and higher mean immature-stage mortality in 34 generations.

### Adult body size

Right-wing lengths were measured in 804 female and 742 male mosquitoes from the blood- and plasma-reared colonies at generations F2, F9, F11 and F24. There was no significant interaction between colony type and generation in either females (F_3, 796_ = 0.461, p = 0.710) or males (F_3, 734_ = 2.345, p = 0.072).

Averaged equally across the four generations, the estimated mean difference in wing length between plasma- and blood-reared females was −0.018 mm (95% CI −0.032 to −0.003 mm), corresponding to approximately 0.58% of the blood-reared colony mean (Holm-adjusted p = 0.032; Fig. 3a). In males, the estimated mean difference was −0.009 mm (95% CI −0.023 to 0.005 mm; Holm-adjusted p = 0.220; Fig. 3b).

**Figure 3.**
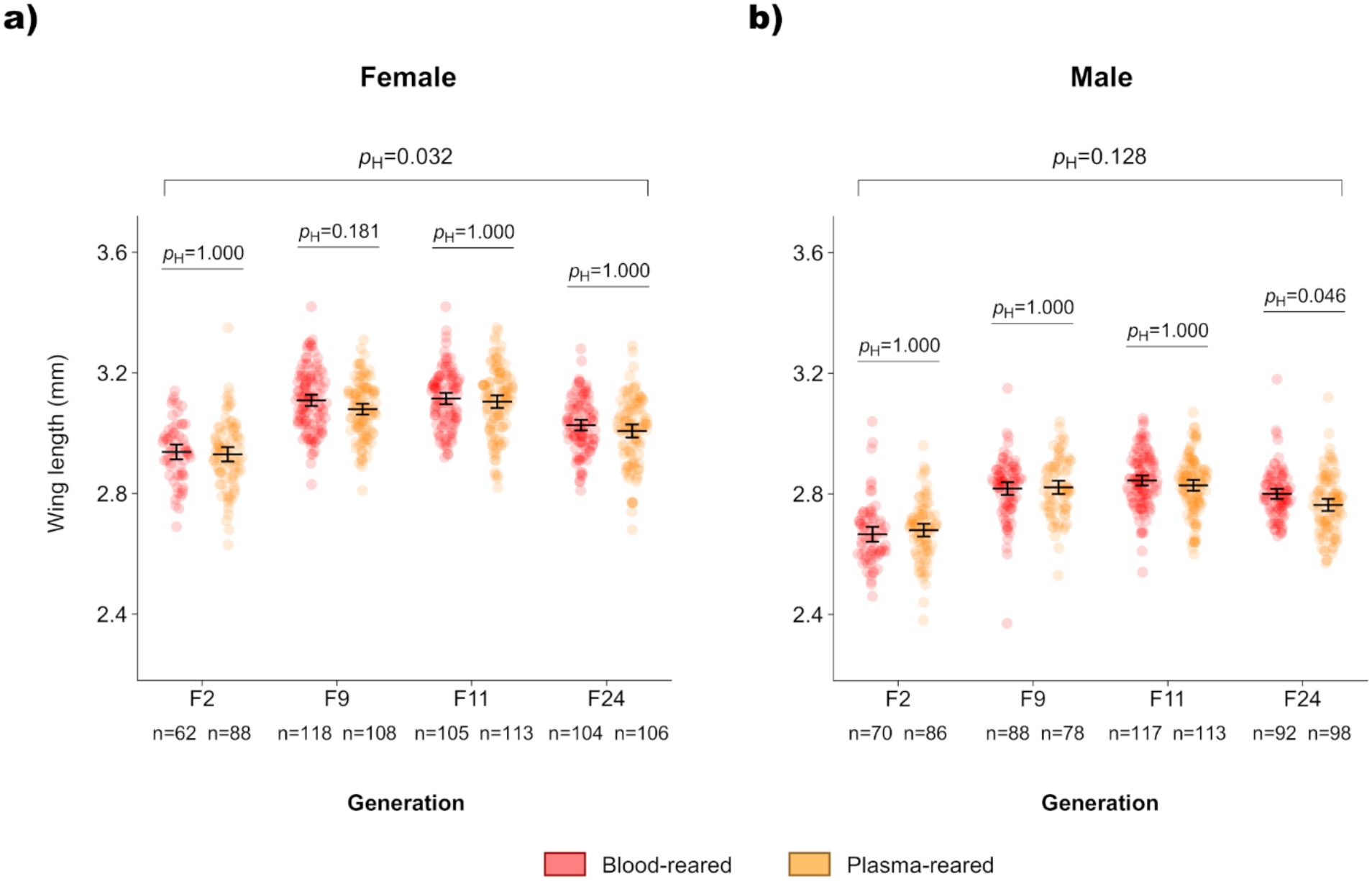
Wing lengths of blood- and plasma-reared *Anopheles stephensi* across four generations. Right-wing lengths of female (a) and male (b) mosquitoes from both colonies were measured at generations F2, F9, F11 and F24. Circles represent individual mosquito measurements. Black horizontal bars and error bars show model-estimated means and pointwise, unadjusted 95% confidence intervals from the colony × generation interaction model, fitted separately for each sex with HC3 robust standard errors. Short brackets show generation-specific plasma-minus-blood contrasts from the interaction model; p_H_ is the Holm-adjusted p value across eight comparisons (four generations × two sexes). The long bracket above each panel shows the overall plasma-minus-blood contrast from the main-effects model; p_H_ is the Holm-adjusted p value across the two sexes. Sample sizes (n) indicate the number of mosquitoes measured in each group.

In exploratory generation-specific comparisons, the only significant difference between colonies after adjustment for eight comparisons was in males at generation F24, where plasma-reared mosquitoes had shorter wings (mean difference, −0.037 mm; 95% CI −0.063 to −0.011 mm; Holm-adjusted p = 0.046), corresponding to approximately 1.3% of the blood-reared colony mean.

### *P. falciparum* infection and development

Three independent membrane feeding assays (MFAs) were conducted using Percoll-enriched gametocytes of *P. falciparum* strain NF54. Mosquitoes from generations F16, F21 and F22 were used in MFA1, MFA2 and MFA3, respectively. In each assay, 61−66 blood-reared and 64−65 plasma-reared females were offered an infectious blood meal via a membrane feeder. Feeding success was 98.9% (188/190) in the blood-reared colony and 99.0% (191/193) in the plasma-reared colony (p = 1.000; Fig. 4a). Survival to day 8, calculated relative to the number of mosquitoes initially placed in each pot, was 90.0% (171/190) and 90.7% (175/193), respectively (p = 0.864; Fig. 4b).

**Figure 4.**
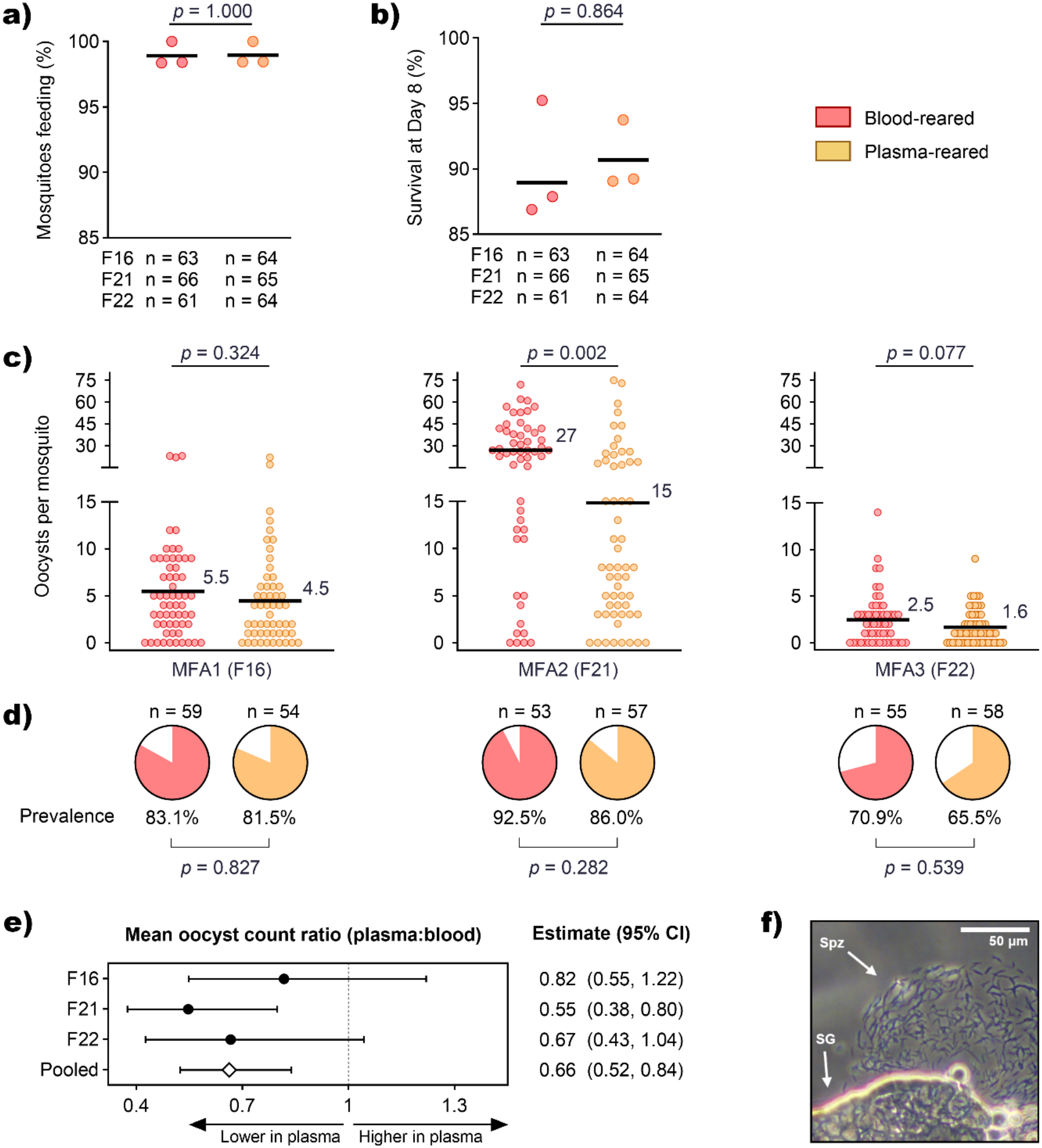
*Plasmodium falciparum* infection and parasite development in blood- and plasma-reared *Anopheles stephensi.* Female mosquitoes from generations F16, F21 and F22 were offered infectious blood meals in three independent membrane feeding assays (MFA1–MFA3). (a) Feeding success and (b) day-8 post-feeding survival. Circles represent observed proportions in individual assays, and horizontal lines indicate pooled proportions. Survival denominators include all mosquitoes initially placed in each pot. (c) Oocyst counts per dissected mosquito, including mosquitoes with zero oocysts. Circles represent individual mosquitoes, and horizontal lines indicate means. (d) Infection prevalence, defined as the proportion of dissected mosquitoes with at least one oocyst. (e) Assay-specific and pooled plasma-to-blood mean oocyst count ratios with 95% confidence intervals derived from negative-binomial regression. (f) Representative phase-contrast microscopy of a ruptured salivary gland dissected from a plasma-reared mosquito 13 days after an infectious blood meal (MFA2), showing released *P. falciparum* sporozoites. SG, salivary gland; Spz, sporozoites. Scale bar, 50 μm. Statistical comparisons were performed using two-sided exact Cochran–Mantel–Haenszel tests stratified by assay (a,b), negative-binomial regression (c,e), and binomial logistic regression (d). Sample sizes (n) indicate the number of mosquitoes assessed for each outcome.

Oocyst counts varied substantially between assays, with mean counts ranging from 2.5 to 27 oocysts per mosquito in the blood-reared colony and from 1.6 to 15 in the plasma-reared colony (Fig. 4c). Across the three assays, the estimated plasma-to-blood mean-count ratio was 0.66 (95% CI 0.52–0.84, p = 0.001), corresponding to approximately 34% fewer oocysts per mosquito in the plasma-reared colony (Fig. 4e). Mean counts were lower in the plasma-reared colony in all three assays, with the largest difference in MFA2 (ratio 0.55, 95% CI 0.37–0.82), followed by MFA3 (0.67, 95% CI 0.44–1.02) and MFA1 (0.82, 95% CI 0.56–1.20) (Fig. 4c). There was no evidence that the effect differed between assays (likelihood ratio test, p = 0.36).

Infection prevalence, defined as the proportion of dissected mosquitoes containing at least one oocyst, ranged from 70.9% to 92.5% in the blood-reared colony and from 65.5% to 86.0% in the plasma-reared colony (Fig. 4d). There was no evidence of a colony difference in infection prevalence in any individual assay (all p ≥ 0.282) or across the three assays combined (plasma-to-blood odds ratio, 0.75; 95% CI 0.43–1.29; p = 0.298).

Salivary gland infection was additionally assessed in mosquitoes from MFA2 at 13 days post-feeding. Sporozoites were detected in dissected salivary glands of plasma-reared mosquitoes, demonstrating that these mosquitoes supported parasite development to the salivary gland stage (Fig. 4f).

## DISCUSSION

Here, we demonstrate that human plasma, without ATP or other phagostimulants, can sustain an *An. stephensi* colony for 42 generations. Feeding success, post-feeding survival, egg laying frequency, egg hatch rates, pupation success, and adult body size differed little between mosquitoes maintained on plasma and those maintained on freshly collected human blood. Plasma-reared mosquitoes remained susceptible to *Plasmodium falciparum* infection and supported parasite development to the sporozoite stage, although oocyst intensities were lower than in blood-reared mosquitoes. The number of eggs laid was also reduced, but this did not preclude long-term colony maintenance.

Across three experiments assessing egg production, overall feeding success in the plasma-reared colony exceeded 95%, showing that human plasma was readily accepted without the need for exogenous phagostimulants. This extends the findings of Baughman et al. [17], who showed that plasma could support reproduction in both *Anopheles* and *Aedes* mosquitoes, but with ATP supplementation. ATP is also included as a phagostimulant in other blood meal alternatives developed for *Anopheles*, including BLOODless [11, 12, 20] and SkitoSnack [7, 21, 22]. Omitting ATP simplifies meal preparation and avoids the associated costs and storage requirements.

Although plasma was readily ingested, egg output among females that laid eggs was approximately one-third lower in the plasma-reared colony than in the blood-reared colony. This reduction may reflect differences in the nutritional composition of plasma and whole blood, particularly the iron and protein contributed by erythrocyte haemoglobin [6, 23, 24].

However, other measures of reproduction and offspring development differed little between colonies. The proportion of females that laid eggs did not differ significantly between colonies, and egg hatch rates remained similar after more than 30 generations of plasma feeding. Across 42 generations, mean pupation success in the plasma-reared colony was less than 2% lower than in the blood-reared colony. The principal reproductive difference between colonies was therefore the number of eggs laid, rather than egg viability or larval development.

Adult body size also differed little between colonies. The estimated reduction in female wing length was less than 1% of the mean in the blood-reared colony. In both sexes, variation in wing length was considerably greater between generations than between colonies. Given the established associations between mosquito body size and vector competence [25], longevity [26], and mating competitiveness [27], the minimal differences observed between colonies are reassuring.

For mosquito colonies used in malaria research, an important consideration when adopting alternative blood meals is whether vector competence is retained. Following membrane feeding with *P. falciparum* parasites, feeding success, post-feeding survival and infection prevalence were similar between colonies, and parasites developed to the sporozoite stage in both. However, plasma-reared mosquitoes had lower oocyst intensities across three independent membrane feeding assays, with a pooled reduction of approximately one-third relative to blood-reared mosquitoes. Although the difference was statistically significant in only one experiment, its direction was consistent, suggesting a colony-associated difference in infection intensity. In contrast, a recent study reported no significant difference in oocyst intensities between mosquitoes reared on SkitoSnack and those reared on bovine blood [21].

The reason for the lower oocyst intensities observed remains unclear. As feeding success was assessed by visible engorgement rather than quantitative measurement of blood meal volume, plasma-reared mosquitoes may have ingested smaller infectious blood meals and consequently taken up fewer gametocytes. Alternatively, differences in nutritional status or the composition of the midgut microbiota following prolonged plasma rearing may have influenced parasite development. Both are known to influence establishment and subsequent development of *Plasmodium* infection in mosquitoes [25, 28, 29, 30].

The implications of the lower oocyst intensities for transmission blocking assays were not assessed in this study. Baseline infection intensity can influence the statistical power and interpretation of these assays, in which candidate interventions are evaluated in terms of relative reductions in oocyst intensity or infection prevalence [31, 32]. Comparing the activity of well-characterised transmission-blocking agents in the two colonies would help determine whether the observed differences in baseline infection intensity have practical consequences for these assays.

A key operational advantage of plasma was its suitability for extended frozen storage. The first plasma pool had been stored at −20°C for 11 months before use and supported colony rearing for a further 16 months. A second pool was used immediately after preparation and remained suitable for colony rearing after nine months of frozen storage. The ability to prepare large plasma stocks in advance reduces reliance on frequent donor collections and allows greater flexibility in colony rearing schedules. With less than 5 mL of plasma used per generation in this study, relatively small volumes of stored plasma could support colony maintenance over extended periods. Using a single plasma pool over successive generations may also reduce variation in meal composition. These advantages may assist in standardising mosquito-rearing protocols, particularly in insectaries where reliable access to blood is limited. Compared with formulated artificial diets, plasma also simplifies meal preparation by avoiding the need for additional nutritional components or feeding stimulants.

Although this study established the feasibility of long-term colony maintenance on human plasma, only one colony was maintained on each diet. Therefore, dietary effects cannot be reliably distinguished from colony-specific effects, including genetic drift and divergence in the microbiota [33]. Egg laying was assessed over a fixed overnight period without quantifying mature ovarian eggs or egg retention, and it is therefore unclear whether the lower number of eggs laid reflected reduced egg production, differences in oviposition timing or behaviour, or a combination of these factors.

The rearing of an *An. stephensi* colony for 42 generations on human plasma establishes its feasibility as a blood meal alternative without the need for added phagostimulants. The observed reductions in egg output and oocyst intensity did not preclude long-term colony propagation or experimental malaria infection. The simplicity of meal preparation, suitability for prolonged frozen storage and reduced reliance on frequent blood collections make plasma a practical alternative to fresh blood for laboratory mosquito rearing.

## METHODS

### Mosquitoes and colony maintenance

Adult *Anopheles stephensi* (Sind-Kasur Nijmegen strain) mosquitoes were maintained under standard insectary conditions at 26°C, 75% relative humidity, and a 12:12 h light:dark photoperiod. Mosquitoes were provided ad libitum access to 8% sucrose supplemented with 0.05% para-aminobenzoic acid (PABA; Sigma-Aldrich).

For each colony type and generation, approximately 800 adult (female and male) mosquitoes aged 4-5 days were housed in BugDorm-1 cages (BugDorm, Taiwan). Prior to feeding, mosquitoes were deprived of sucrose for 3-4 h.

### Blood and plasma sources

Fresh human blood was obtained from consenting adult volunteers under Human Research Ethics Committees of QIMR Berghofer (Reference Number P1537). Donors were screened for blood-borne infections in accordance with institutional requirements. Whole blood was collected into lithium-heparin vacutainer tubes (BD, USA) and routinely provided to mosquitoes within 1 h of collection.

Non-clinical-grade fresh frozen human plasma derived from therapeutic phlebotomy was supplied by Australian Red Cross Lifeblood (supply agreements 17-12QLD-06, 20-01QLD-14). Plasma from mixed blood-type donors was thawed, aliquoted and refrozen at −20°C until use. Plasma pool 1 was prepared 11 months before first use and used from generation F1 to generation F24 (approximately 27 months after plasma pool preparation). Plasma pool 2 was prepared two weeks prior to using it for the first time and used from generation F25 to generation F42 (approximately 9 months after plasma pool preparation). All plasma aliquots were stored at −20°C and thawed at 37°C immediately prior to feeding.

### Mosquito feeding and establishment of the plasma-reared colony

Mosquitoes were offered either fresh human whole blood or thawed human plasma using a water-jacketed glass membrane feeder connected to a waterbath maintained at 37°C and covered with Parafilm® (Amcor, Australia). Approximately 6–8 mL blood (large glass feeder) or 4–4.5 mL plasma (small glass feeder) was provided per feed.

To establish the plasma-reared colony, one cage of blood-reared mosquitoes (approx. 400 females, 400 males) aged 4–5 days were starved of sucrose for 24 h before being offered 4−4.5 mL thawed plasma using a water-jacketed glass membrane feeder for approximately 3 h, until no more mosquitoes were probing.

### Oviposition and larval rearing

To encourage oviposition, two paper cups half-filled with reverse-osmosis (RO) water were placed in each cage three days after feeding and left overnight. Eggs were transferred to trays containing 2.2 L RO water for hatching. Four days after flooding, first- and second-instar larvae (L1/L2) were thinned to a density of approximately 400 larvae (blood-reared colony mean: 397; median 396; plasma-reared colony mean: 392, median 391) per tray containing 2.2 L RO water. L1 larvae were maintained at 29°C and 70% relative humidity and fed a mixture of Liquifry (No1, Interpet, UK) and Micron powder (Sera, Germany), while later stage larvae received Vipan powder (Sera, Germany).

Larvae from the blood-reared colony were reared in eight trays, while larvae from the plasma-reared colony were reared in three or four trays. Pupae were counted and collected on days 10–12 post-egg laying and transferred to BugDorm-1 cages (BugDorm, Taiwan) for eclosion, while dead larvae and dead pupae were counted and removed. Any remaining larvae were collected on day 12 or 13 and transferred to adult cages. Pupation and larval mortality rates were monitored at every generation.

### Egg laying and hatch rates

Three independent experiments with mosquitoes from generations F30, F31, and F32 were conducted. One feeding pot per colony was used in each experiment. Groups of 28–35 females were distributed in mesh-covered paper cups and starved of sucrose for 18–19 h before being offered blood or plasma meal for 30 min through a glass-jacketed membrane feeder at 37°C. Whole blood was collected in lithium-heparin tubes, and frozen plasma was thawed at 37°C and mixed before feeding. Unfed females were removed, and fed females were transferred to BugDorm-1 holding cages (BugDorm, Taiwan) containing an equal number of males.

Three days after feeding, up to 30 surviving females selected for the oviposition assay were placed individually in 50 mL centrifuge tubes containing RO water, cotton wool and filter paper (Whatman Grade 1, Cytiva) [17]. After an 18 h oviposition period, the filter paper containing eggs was removed from each tube and photographed using a smartphone camera. Eggs were counted manually from the photographs using ImageJ. Each egg clutch was then transferred to an individual weighing boat containing pre-warmed RO water and Micron powder (Sera, Germany), and maintained at 29°C and 70% relative humidity. Hatching was assessed at 24 h intervals for seven days. Emerged larvae were counted and removed to minimise cannibalism.

### Wing length measurements

Male and female mosquitoes from four generations (F2, F9, F11 and F24) were frozen at −20°C until dissection. The right wing of each mosquito was removed from the thorax using Dumont #5 forceps and a 27-gauge insulin syringe (Terumo), placed on a microscope slide and secured with tape. Wings were examined under a stereomicroscope with an eyepiece graticule and photographed using a smartphone camera. A stage micrometer was used to calibrate the image scale in ImageJ before each imaging session. Wing length was measured manually using ImageJ (version 1.51n; US National Institutes of Health) from the alular notch to the end of the third radial branch, excluding the fringe hairs.

### *P. falciparum* membrane feeding assays

The susceptibility of plasma-reared and blood-reared *Anopheles stephensi* mosquitoes to *P. falciparum* infection was evaluated using an enriched membrane feeding assay (MFA) with *P. falciparum* NF54 gametocyte cultures. Female mosquitoes from generations F16, F21, and F22 were used in three independent feeding experiments. At 4–5 days post-emergence, one pot (MFA1 and MFA3) or two pots (MFA2) of approximately 65 female mosquitoes were prepared from each colony and provided with an 8% sucrose solution containing 0.1% methylparaben (Sigma-Aldrich) for 24 h. Mosquitoes were then starved of sucrose for 5–6 h before membrane feeding.

*P. falciparum* NF54 parasites were maintained in asexual culture for 8–14 days before being adjusted to 1% ring-stage parasitaemia and transferred to six-well plates to induce gametocytogenesis using the ‘crash’ method. Parasites were cultured in RPMI 1640 supplemented with HEPES (Gibco), HT supplement (Gibco), 10% heat-inactivated pooled human serum, and human erythrocytes (Lifeblood) at 5% haematocrit, under an atmosphere of 90% N_2_, 5% O_2_, and 5% CO_2_ [34]. Gametocyte cultures were maintained by daily partial medium replacement, and development was monitored by microscopic examination of Giemsa-stained blood smears. Mature gametocyte cultures exhibiting exflagellation were selected for membrane feeding.

Gametocytes were enriched by layering the culture onto a 65% Percoll density gradient and centrifuging at 1,500 × g for 15 min at 37°C. The enriched gametocyte pellet was washed twice with prewarmed RPMI 1640 and resuspended in malaria-naïve donor erythrocytes and AB serum (Lifeblood) to a final volume of 1.3 mL at 50% haematocrit [35].

Mosquitoes were allowed to feed through Parafilm membranes using water-jacketed glass feeders connected to a circulating water bath maintained at 37°C. Feeding was conducted for 15–30 min, until at least 95% of mosquitoes were visibly engorged and no longer diuresing. Following feeding, mosquitoes were provided with an 8% sucrose solution supplemented with 0.05% para-aminobenzoic acid (Sigma-Aldrich) and maintained at 26–28°C and 65–85% relative humidity under a 12:12 h light–dark cycle.

Midgut infection was assessed 8–9 days post-feeding. Mosquito mortality was recorded at the time of dissection, and surviving mosquitoes were visually examined for gravidity to confirm ingestion of a blood meal. Midguts were dissected, stained with 0.5% mercurochrome solution for 15 min, and examined by light microscopy at 100× magnification. Oocysts were manually counted and infection prevalence and intensity were determined from the proportion of mosquitoes having at least one oocyst, and the number of oocysts per midgut including zeros, respectively.

In the second membrane feeding experiment (MFA2; F21) salivary gland infection was additionally assessed at 13 days post-feeding using mosquitoes from a second pot. Salivary glands were dissected from surviving mosquitoes and examined for the presence of sporozoites by phase-contrast microscopy at 100× magnification. Salivary glands were ruptured by gently tapping the coverslip to release sporozoites for microscopic examination.

### Statistical analysis

All analyses were performed in R (version 4.5.2), and figures generated with R (version 4.5.2) and GraphPad Prism (version 10.3.0, GraphPad Inc.).

Egg laying Feeding success and survival were compared between colonies using two-sided exact conditional Cochran–Mantel–Haenszel (CMH) tests stratified by experiment. Egg laying was analysed using a two-part hurdle model. First, a binomial GLM with a logit link modelled whether a female laid at least one egg. Second, a zero-truncated Conway-Maxwell-Poisson (CMP) generalised linear model was fitted to positive egg counts. Model fit was assessed with simulation-based residuals (DHARMa) and by comparing observed and simulated numbers of zero-egg females, mean positive clutch size and largest clutch. As a sensitivity analysis, we repeated the analysis of positive egg counts using Gaussian linear models with heteroscedasticity-consistent (HC3) standard errors, tested by HC3 Wald F tests. Analyses were done in R using the packages emmeans, sandwich, lmtest and glmmTMB. Hatching was analysed separately using beta-binomial regression with a logit link, with the hatched and unhatched counts for each female as the response. As a sensitivity analysis, individual hatch proportions were compared between colonies using a two-sided, unpaired Wilcoxon rank-sum test. All regression models included colony and categorical experiment as fixed effects.

Pupation success and immature-stage mortality were monitored in both colonies across all 42 generations. To standardise the observation period across generations, individuals recorded on day 13 were retrospectively classified as remaining larvae on day 12, irrespective of their developmental stage at the time of collection. For each outcome, pan-level rates were averaged within each colony and generation, giving equal weight to each pan. Plasma-minus-blood differences were summarised separately for generations F1−F24 (Plasma Pool 1), and F25−F42 (Plasma Pool 2), giving each generation equal weight. Pans containing fewer than 350 or more than 450 recorded individuals were excluded to minimise the potential influence of variation in larval density. This resulted in the exclusion of three pans from the plasma-reared colony (one at F2 and two at F7). Differences were summarised using the arithmetic mean, sample standard deviation (SD), minimum, and maximum. No hypothesis tests were performed.

Wing length was analysed separately for female and male mosquitoes using ordinary least-squares linear models fitted with the lm function in R. The primary model included colony type (blood or plasma) and generation (F2, F9, F11 and F24) as categorical fixed effects, without an interaction. From this model, the overall plasma–blood difference was estimated as the contrast between colony means averaged with equal weights across the four generations. The p-values for these two sex-specific contrasts were Holm-adjusted. The overall difference was also expressed as a percentage of the blood mean, with a 95% confidence interval derived by the delta method. As a secondary analysis, a colony type × generation interaction was added. The interaction was tested against the main-effects model with a heteroscedasticity-robust Wald F-test. The interaction model was also used to estimate plasma–blood contrasts within each generation, with Holm adjustment across eight comparisons (four generations × two sexes). Heteroscedasticity-consistent (HC3) standard errors were used for all estimates, confidence intervals and tests (vcovHC, sandwich package; waldtest, lmtest package). Estimated marginal means, contrasts and 95% confidence intervals were obtained using the emmeans package. Confidence intervals are pointwise and not adjusted for multiplicity.

In membrane feeding assays, feeding success and day-8 survival were summarized as pooled proportions with Wilson 95% confidence intervals. Colonies were compared using exact CMH tests stratified by assay. Oocyst counts, including zeros, were analysed separately within each assay using negative-binomial (NB2) regression with a log link, and then pooled with colony and experiment as fixed effects. Colony differences were reported as mean-count ratios with 95% confidence intervals. Infection prevalence was defined as the proportion of dissected mosquitoes with at least one oocyst. Prevalence was compared between colonies using binomial logistic regression (logit link), fitting the model separately for each experiment and then pooled with colony and experiment as fixed effects. Significance was assessed using Wald tests. All tests were two-sided. Model convergence was checked, and model fit was assessed using DHARMa simulated residuals, including checks for dispersion, excess zeros, and outliers.

## ACKNOWLEDGMENTS

We give our thanks to all blood donors past and present whose help supports the QIMR Berghofer *An. stephensi* colony, and to Dr Itaru Anraku for managing the PC3 Facility. We thank Dr Zuleima Pava, Gregory J. Robinson, and Jenny M. Peters for their assistance with membrane feeding assay experiments and mosquito dissections.

## AUTHOR CONTRIBUTIONS

Conceptualisation (S.A.L.); Methodology (S.A.L., J.M.H., S.O.); Data analysis (S.A.L., S.O.); Experimentation and investigation (S.A.L., J.M.H.); Provision of resources (B.E.B., F.H.A.); Data curation (S.A.L., J.M.H.); Original draft of manuscript (S.A.L.); Review and editing of manuscript drafts (S.A.L, B.E.B., J.M.H., F.H.A., S.O.); Generating figures and visualisation of data (S.A.L.); Supervision (S.A.L., F.H.A., B.E.B.); Project administration (S.A.L., J.M.H., F.H.A., B.E.B.); Funding acquisition (B.E.B.).

## DATA AVAILABILITY

Data supporting the findings of this study are available in the Supplementary Information file and from the Corresponding Author upon request.

## SUPPLEMENTARY INFORMATION

Raw data are provided in the supplementary material.

